# Modelling passive targeting in nanoparticle-mediated drug delivery

**DOI:** 10.64898/2026.12.24.776604

**Authors:** S.O. Karakhim, P.F. Zhuk, S.O. Kosterin

## Abstract

To investigate passive targeting in nanoparticle drug delivery, we developed a model to describe the equilibrium distribution of a drug between the cytosol and extracellular space, mediated by nanoparticles. The model accounts for the spontaneous formation of drug–nanoparticle complexes in the extracellular medium and the passive diffusion of drugs, nanoparticles, and their complexes into the cytosol of the target cell. It has been shown that linear relationships exist between drug and nanoparticle concentrations, enabling the calculation of the equilibrium constants for all process steps, provided that the equilibrium concentrations of all components in either the extracellular space or the cytosol are known. Furthermore, the model demonstrates that increasing the administered drug dose at a fixed extracellular nanoparticle concentration leads to an approximately proportional increase in the intracellular drug concentration, whereas increasing the nanoparticle dose at a fixed drug dose causes the total intracellular drug concentration (i.e. the sum of nanoparticle-bound and unbound drug) to remain within a relatively narrow concentration range between two plateau levels.

## Introduction

Treating severe diseases such as cancer or neurological disorders (for example, Alzheimer’s disease, Parkinson’s disease and stroke [1]) requires not only the development of new potent pharmaceuticals but also effective methods for their targeted delivery to affected cells. Because many drugs cross cell membranes very slowly, auxiliary substances are used to accelerate this process, as they cross cell membranes much more readily. These substances are also capable of capturing drugs and transporting them into cells, thus significantly enhancing their therapeutic efficacy. They are primarily colloidal particles in the nanometre range, approximately 1 to 100 nm in size [2–4]. Because of their high specific surface area, nanoparticles are more surface reactive than the bulk phase, enabling them to readily adsorb ions and molecules from the surrounding solution.

The process of delivering drugs to an affected cell using nanoparticles is highly complex, involving multiple stages, from selecting the nanoparticle material and modifying its surface to releasing the drugs within the cell and enabling their utilisation. At each stage, researchers can adjust nanoparticle properties using various materials and chemical approaches to optimise delivery efficiency. Developing a mathematical model that incorporates the most critical stages and their sequence makes it possible to evaluate each step’s contribution to the overall outcome and determine the optimal delivery conditions. Before examining the various models, let us briefly review the key stages involved in nanoparticle preparation and the mechanisms by which nanoparticles deliver drugs into cells.

Nanoparticles are synthesised from a broad range of inorganic and organic materials, including metals (gold, silver and platinum), metal oxides (such as iron, cerium, zinc and titanium oxides), silicon dioxide, semiconductors or quantum dots (cadmium sulphide, cadmium selenide and zinc sulphide), carbon-based nanomaterials (fullerenes, carbon nanotubes, graphene and nanodiamonds), as well as polymers (chitosan, collagen, polyethylene glycol and polyvinyl alcohol), dendrimers and cell-penetrating peptides (CPPs) [2, 4–13]. Nanometre-sized liposomes and micelles are also widely used for targeted drug delivery [2, 5–7].

The size of nanoparticles allows them to penetrate cells and organelles through membranes and biological tissues via various routes because their size is comparable to that of most biological molecules. They can be administered into the body through intravenous, intraperitoneal, dermal/transdermal, oral and mucosal delivery routes [2]. In addition to cellular and subcellular barriers, nanoparticles must overcome biological barriers such as the skin, mucus, blood and extracellular matrix, depending on the route of administration [2, 14].

The efficiency of cellular uptake is significantly influenced by the physicochemical properties of nanoparticles, such as their size, shape, surface charge and surface chemistry [15]; modifying these properties enables their variation across a wide range. The use of nanoparticles as drug carriers facilitates the delivery of encapsulated, dispersed, absorbed or conjugated drugs to affected cells (target cells), increasing the local drug concentration in these cells while reducing the overall drug dose, thus lowering treatment costs and preventing adverse side effects.

The methods used to anchor drugs to nanoparticles can be roughly divided into physical and chemical methods [12, 16]. In the first case, drugs are anchored to nanoparticles through hydrophobic interactions or adsorption. In this case, both drug binding to the nanoparticle, and drug release are governed by an equilibrium constant. The drug release process occurs without the assistance of intracellular or extracellular stimuli.

The covalent attachment of drug molecules to nanoparticles is classified as a chemical conjugation method. Such conjugates are generally more stable than nanoparticle–drug complexes produced through physical methods. The drug remains stably retained by the nanoparticle until nanoparticles accumulate in the affected cell and the drug is released in response to intracellular stimuli such as ions, endogenous signalling peptides, enzymes, reactive oxygen species and pH, as well as extracellular stimuli such as light, temperature and a magnetic field [2].

Targeted drug delivery methods are classified as passive or active [17–19]. When drugs are delivered to cells through non-specific interactions between nanoparticles and cells, the delivery method is considered passive. In this case, nanoparticles may be taken up by both healthy and diseased cells. Numerous studies have shown that, despite their lack of specificity, nanoparticles can passively accumulate in tumours because of the enhanced permeability of tumour capillaries and their retention in tumour tissues (the EPR effect) [17, 20, 21].

If receptors are present on the target cell surface, an active targeting method can be used for drug delivery. In this approach, a ligand is attached to the nanoparticle surface and binds to receptors on the target cells, ensuring a specific interaction between the affected cells and the drug-loaded nanoparticles.

Elucidating the mechanisms by which drugs and nanoparticles penetrate the cell plasma membrane is one of the most important and, at the same time, most complex challenges. According to Sugano et al. [22], the view has long prevailed that the primary route by which drugs enter cells is passive diffusion through the lipid bilayer of the biological membrane. However, proteins capable of transporting drugs across the cell membrane were later discovered. The authors suggest that these carrier proteins facilitate the entry of drugs with low passive permeability into the cell (see also [23]). They therefore suggest that drugs can enter cells not only through passive diffusion but also via a carrier protein-mediated mechanism. Dobson and Kell [24], as well as Kell et al. [25], reject the possibility that passive drug transport into cells can occur in the absence of carrier proteins. They argue that hundreds of carrier proteins are known; therefore, even when such proteins have not been identified for a particular drug, it can be assumed with a high degree of certainty that they will eventually be found. Consequently, in their view, the transmembrane drug transport occurs through a carrier protein-mediated mechanism. Notably, large macromolecular drugs, such as genetic material or proteins, are often designed to enter target cells via non-specific or receptor-mediated endocytosis [26].

Many mechanisms are involved in the transport of nanoparticles across cell membranes, reflecting the great diversity of nanoparticles. The mechanism depends on the nanoparticle’s size, shape, surface charge, hydrophobicity, surface modification conditions and the nature of the drug [3, 27, 28], as well as on the cell type [11] and even the nanoparticle concentration [29, 30].

All mechanisms of cellular nanoparticle uptake can be divided into two broad groups: direct translocation across the plasma membrane and endocytosis, which are energy-independent and energy-dependent processes, respectively. Each group comprises several distinct mechanisms.

Based on analysis of experimental data, most researchers believe that the primary route by which nanoparticles enter cells is endocytosis [11, 27, 31]. Researchers primarily identify four main types of endocytosis [3, 28]: clathrin-mediated endocytosis, caveolae-mediated endocytosis, clathrin- and caveolae-independent endocytosis and macropinocytosis. A characteristic feature of any endocytic mechanism is the uptake of substances located outside the cell and their retention within a vesicle formed from the plasma membrane. Kettler et al. [3] noted that each type of endocytosis is characterised by a specific vesicle size and the protein involved in its formation: in clathrin-mediated endocytosis, the vesicles are approximately 120 nm in size; in caveolae-mediated endocytosis, they are approximately 80 nm; in clathrin- and caveolin-independent endocytosis, they are approximately 50 nm; and in macropinocytosis, they range in size from 100 nm to 5 μm.

These authors [3] note that substances adsorbed onto the cell membrane can also be taken up, referring to this mechanism as “adsorptive macropinocytosis” (see also [11]). Analysing experimental studies on nanoparticle penetration into cells, they emphasize that, in most of the reviewed studies, the nanoparticles exceeded the threshold size for diffusion. Accordingly, they maintain that the possibility of non-endocytic mechanisms for nanoparticle uptake, such as diffusion or active transport, remains a matter of debate.

The other authors [11] cite experimental studies in which nanoparticles entered cells through mechanisms other than endocytosis, collectively referred to as direct translocation.

Several mechanisms of direct translocation across the plasma membrane have been identified [11, 19, 29, 32, 33]: the formation of transient pores or gaps within the membrane; inverted micelle formation; the carpet-like model, in which nanoparticles at sufficiently high concentrations can cover the cell membrane surface like a carpet, disrupting the membrane’s structural integrity and leading to micelle formation or direct translocation through the disrupted bilayer; membrane thinning; membrane fusion; and passive diffusion across the cell membrane.

These mechanisms, which deliver drugs directly into the cytosol via a non-endocytic route, are particularly important for protein targeting. When proteins cross the cell membrane through endocytosis, they become trapped in endosomes/lysosomes, where they are gradually degraded and unable to reach their target subcellular structures. As demonstrated experimentally, direct translocation mechanisms deliver proteins directly into the cytosol, bypassing endosomes/lysosomes, and thus preventing the complications described above [19, 34].

Thus, the study of targeted drug delivery into cells is a rather complex process. It can be roughly divided into several stages: the creation of a nanoparticle with the required properties; its behaviour in the extracellular space and near the cell membrane; interaction with the cell membrane and penetration into the cytosol; movement to the target within the cytosol and interaction with components of the intracellular environment; and, finally, drug release from the nanoparticle. Therefore, theoretical studies are often performed separately for the individual stages. For example, researchers are using computer simulations to investigate how nanoparticles penetrate the cytosol [35, 36], how this process is influenced by various factors [37–39] and how to control drug release from nanoparticles [40–42].

As Åberg [31] pointed out, there is still no universally accepted general kinetic model for targeted drug delivery to affected cells, that is, a model that accounts for all possible mechanisms of interaction between nanoparticles and drugs, their interactions with cell membranes, drug release and drug utilisation within the cell, as discussed above. Few studies have measured kinetic parameters such as rate constants, and the scientific literature on the kinetics of the intracellular distribution of nanoparticles remains limited. He therefore proposed a model for delivering drug-loaded nanoparticles into cells via endocytosis, as the few studies he was able to identify focused predominantly on nanoparticle transport through endocytosis. The author emphasises that the model presented neither generalised nor precise enough to describe every detail of systems involving different types of nanoparticles and cells. Instead, it reflects only those important aspects that must considered in the process under investigation.

In the model proposed by Åberg [31], three stages can be identified: nanoparticle adsorption on the cell membrane surface, internalisation, and movement from one endosome to another. The internalisation rate is proportional to the number of nanoparticles adsorbed on the cell membrane, which in turn varies according to an adsorption equation analogous to the Langmuir equation. To describe these processes, it is necessary to experimentally measure both the number of nanoparticles adsorbed on the membrane surface and the number inside the cell. This is the core of the model, which can be extended to account for nanoparticles moving into early endosomes and subsequently into late endosomes, with this movement described as irreversible. The model does not consider nanoparticle exit from endosomes, but the author notes that this process can be incorporated once its mechanism is precisely understood.

In general, the basic model comprises four parameters, whilst the extended version includes two additional parameters. All of these parameters can be calculated provided that the numbers of nanoparticles inside the cell and adsorbed onto the cell membrane surface can be measured.

Åberg [31] notes that his aim in presenting a kinetic model of nanoparticle-mediated delivery into a cell was to encourage further research on nanoparticle kinetics, given the extremely limited number of kinetic studies in this field. Accordingly, this study presents another model of the equilibrium distribution of drugs between the cytosol and extracellular space, mediated by nanoparticles. The model considers the stages of drug binding to nanoparticles, diffusion across the cell membrane, and drug release inside the cell. The model enables estimation of how drug and nanoparticle concentrations within the cell change as their doses increase. Analysis of the model revealed linear relationships that allow calculation of the equilibrium constants for the various steps, as well as the intracellular drug and nanoparticle concentrations, provided their extracellular concentrations are known.

### Model of nanoparticle-mediated drug delivery into cells

The Åberg model [31] was developed for relatively large nanoparticles that enter cells via endocytosis. In this model, the drug is not explicitly represented; it considers only the presence of nanoparticles capable of carrying the drug and does not account for drug release from the nanoparticle. In contrast, the model we developed considers both the formation of drug–nanoparticle complexes and the release of the drug into the cytosol. It is suitable for relatively small nanoparticles and drugs that can aggregate to form complexes. The resulting complexes, nanoparticles and drugs penetrate the cell membrane by diffusion. This model was developed to assess the extent to which the drug concentration in the cytosol can be varied using the administered doses of the drug and nanoparticles; to determine whether the concentrations of the drug, nanoparticles and complexes in the cytosol can be calculated from their concentrations in the extracellular medium; and to establish whether the equilibrium constants for each step of the studied process can be determined.

A kinetic scheme describing redistribution of drugs, nanoparticles and the complexes they form across the cell membrane can be represented as follows:

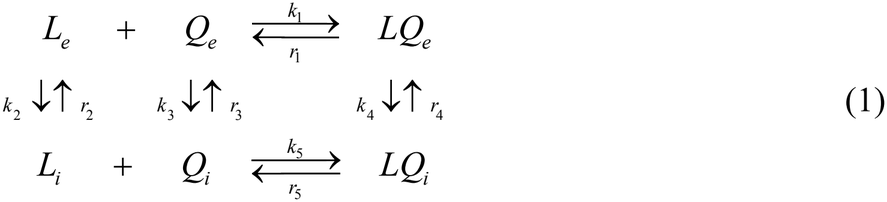

Some amount of nanoparticles with a total concentration of *Q*_0_ is added to the extracellular medium (denoted by the index *e*), which contains the drug at a total concentration of *L*_0_. A single nanoparticle can bind a single drug molecule to form complex *LQ*. The complexes may form through physical adsorption or electrostatic interactions. In the latter case, the drug molecules and nanoparticles may carry opposite charges, and the electrical neutrality of the resulting complex may facilitate its transport across the cell membrane.

The equilibrium concentrations of the complexes [*LQ*_*e*_], the drug [*L*_*e*_] and the nanoparticles [*Q*_*e*_] are related by the equilibrium constant 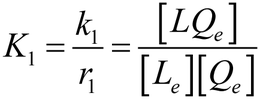. The resulting complexes, as well as the nanoparticles and the drug, can penetrate the intracellular space (denoted by the index *i*) across the cell membrane through diffusion. The rates of these processes are determined by the corresponding rate constants.

In the model, the cell membrane is treated as a surface separating two compartments; its thickness is negligible, and its presence does not impede the diffusion of drugs, nanoparticles or complexes.

In the intracellular space (cytosol), the equilibrium among the concentrations of complexes [*LQ*_*i*_], drug molecules [*L*_*i*_] and nanoparticles [*Q*_*i*_] is described by the equilibrium constant 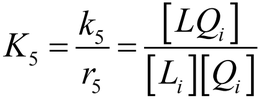. We assume that the volumes of the extracellular and intracellular spaces are equal. We also assume that cell penetration occurs sufficiently rapidly relative to other processes that may affect the concentrations of drugs, nanoparticles, and complexes in both the extracellular and intracellular environments, so that equilibrium is established in the system after a short period. We also assume that all solutions are ideal and describe the system under investigation in terms of concentrations rather than activities.

At equilibrium, the ratios of drug, nanoparticle, and complex concentrations in the extracellular and intracellular environments will be determined by the corresponding equilibrium constants: 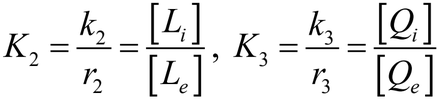, and 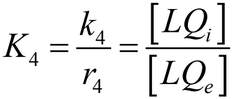.

For the mechanism described by kinetic scheme (1), the equilibrium constants of the individual steps are not independent; instead, they satisfy the following relationship:

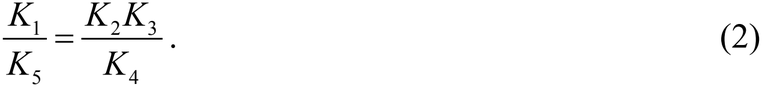

It follows from Equation (2) that the ratio of the complexes’ dissociation constants determines the ratio of the equilibrium constants for the steps responsible for substance diffusion across the cell membrane.

To analyse mechanism (1) under equilibrium conditions, taking into account the existence of relation (2), the rate constants in its kinetic scheme can be replaced with the following equilibrium constants:

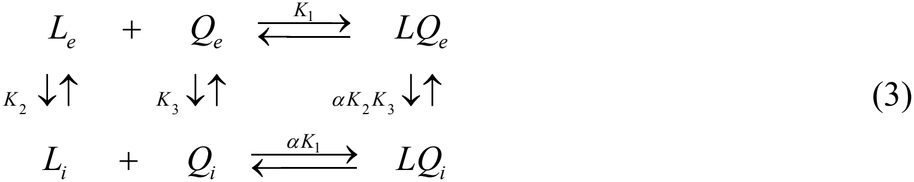

In kinetic scheme (3), *α* is the ratio of the equilibrium constants for the steps labelled as in kinetic scheme (1).

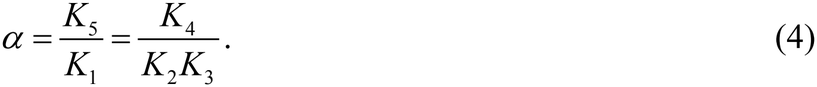

The coefficient *α* reflects the extent to which the equilibrium constant for complex formation in the intracellular space differs from that in the extracellular space. Its value also indicates the extent to which the equilibrium constant for the complex’s transmembrane distribution exceeds the equilibrium constants for the transmembrane distribution of nanoparticles and drugs.

The following equations apply to mechanism (3) at equilibrium:

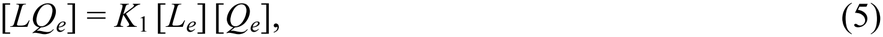

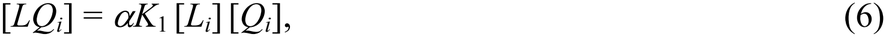

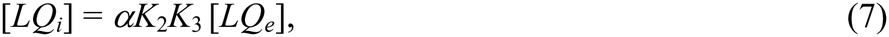

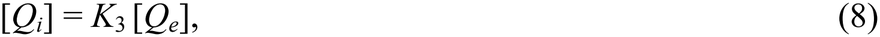

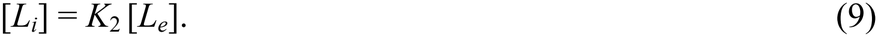

It is also possible to write two mass-balance equations for the drug and the nanoparticles as follows:

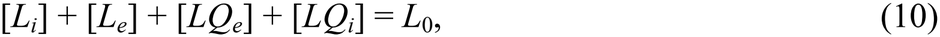

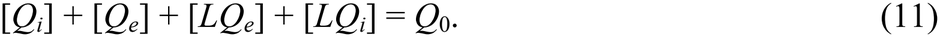

Equations (5) through (11) represent a mathematical model of mechanism (3). Solving these equations enables us to determine the concentrations of the drugs, nanoparticles and their complexes in both the extracellular space and the cytosol, expressed in terms of the initial drug and nanoparticle concentrations and the equilibrium constants for each step as follows:

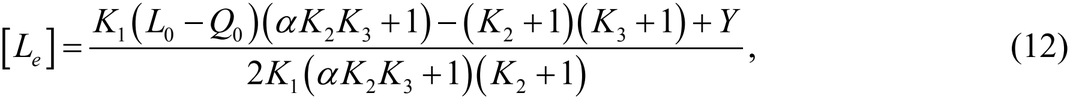

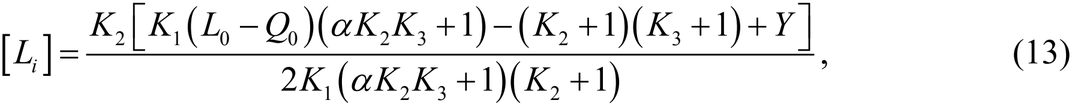

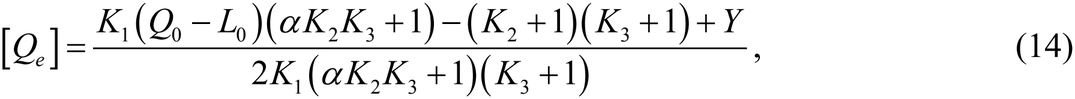

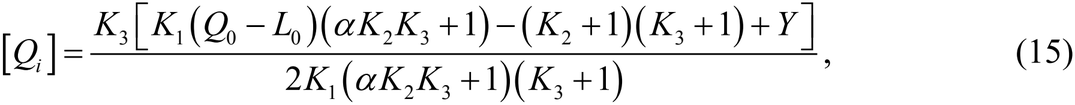

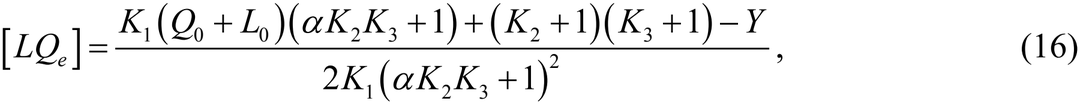

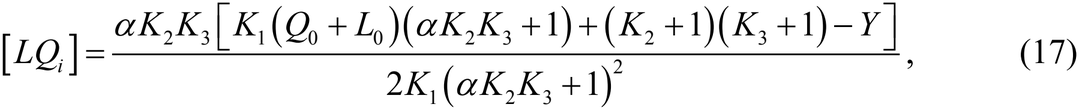

where 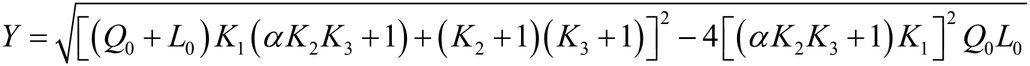.

It is also possible to calculate the total concentrations of drugs, nanoparticles and complexes in the extracellular and intracellular compartments as follows:

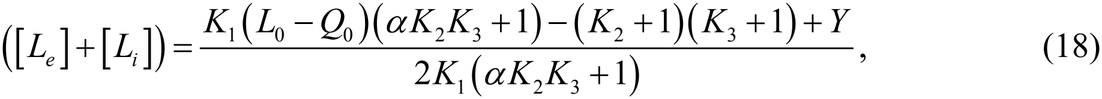

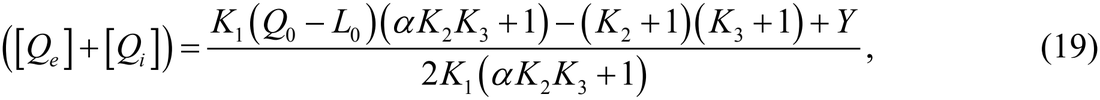

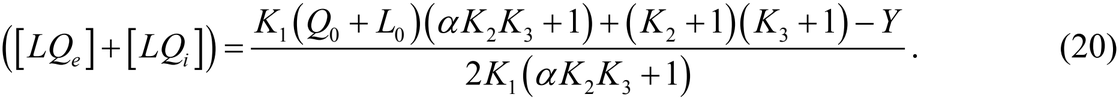

Adding Equations (18) and (20) yields Equation (10); adding Equations (19) and (20) yields Equation (11); and subtracting Equation (19) from Equation (18) gives the same result as subtracting Equation (11) from Equation (10). Consequently, adding Equations (18) and (19) yields the following equation:

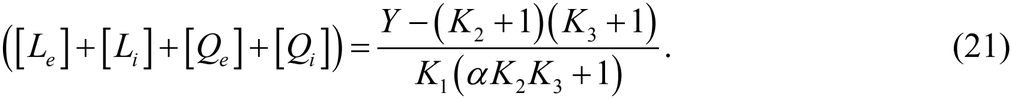

Equations (18)–(20) are of the same type. The denominators contain the product of two factors associated with the steps involved in dissociating complex *LQ*_*e*_ (*K*_1_) and transporting it into the cytosol (*αK*_2_*K*_3_ + 1). The numerators consist of three terms, two of which are identical, whilst the third is expressed as the sum (*L*_0_ + *Q*_0_) for complexes, the difference (*L*_0_ – *Q*_0_) for the drug and the difference (*Q*_0_ – *L*_0_) for nanoparticles.

Parameter *Y* can be expressed not only as the sum (*L*_0_ + *Q*_0_), but also as the differences (*L*_0_ – *Q*_0_) and (*Q*_0_ – *L*_0_):

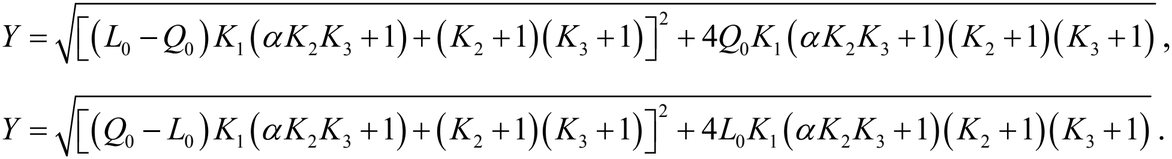

Notably, depending on the sequence in which Equations (5)–(11) are solved, the equations for the equilibrium concentrations of the drug and the nanoparticles may take a different form:

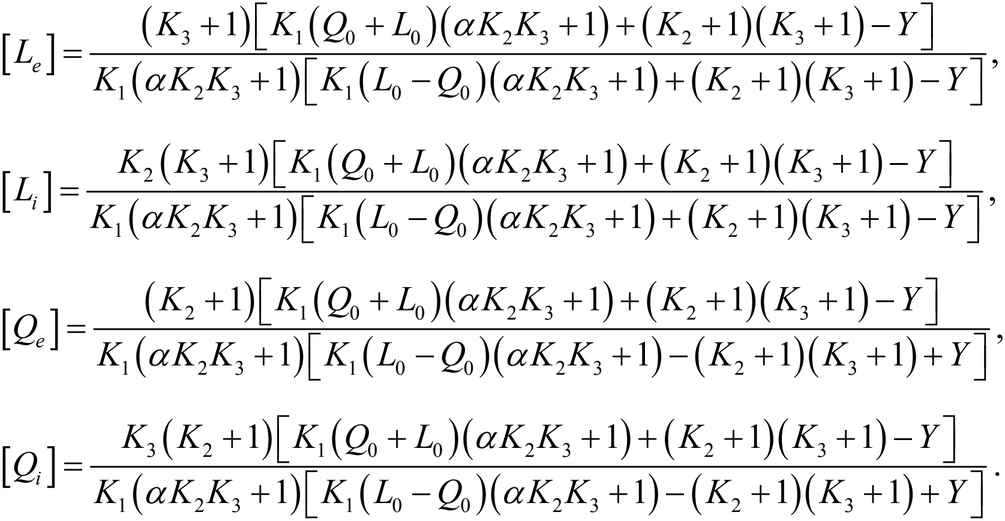

Nevertheless, these equations are identical to Equations (12)–(15), respectively.

### Determining the kinetic constants for model (3)

Mathematical transformations make it possible to eliminate the square roots from Equations (12)–(17) and obtain the following equations:

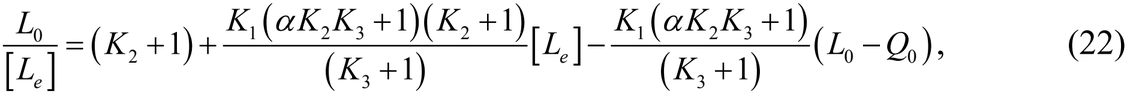

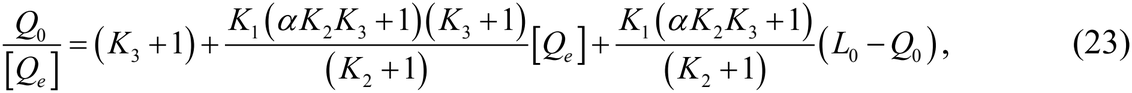

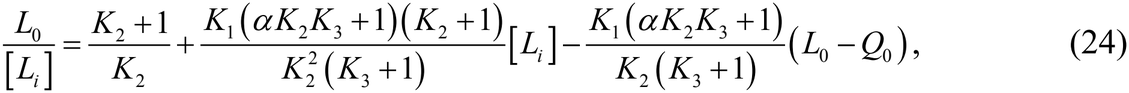

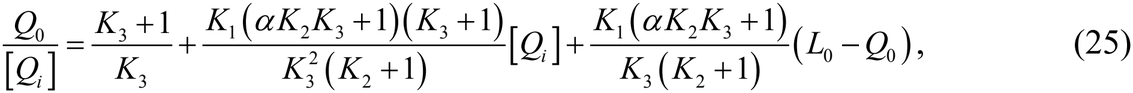

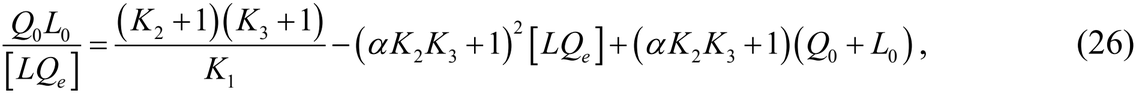

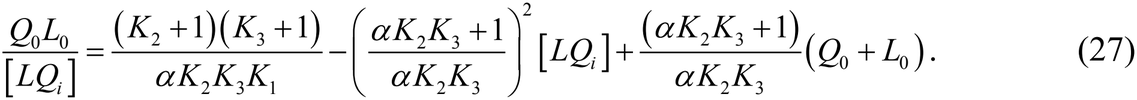

To determine the concentrations of the drug, nanoparticles and complexes in the cell cytoplasm when their concentrations in the extracellular space are known, or conversely, to calculate their concentrations in the extracellular space from known cytosolic concentrations, it is necessary to determine the equilibrium constants *K*_2_, *K*_3_ and *αK*_2_*K*_3_.

Equations (22) – (25) can be used to calculate the equilibrium constants when the study is conducted at identical initial concentrations of the drug and nanoparticles, with *L*_0_ – *Q*_0_ = 0. Under these conditions, the equations become linear, allowing the constants *K*_2_ and *K*_3_ to be determined from the intercept of the straight line on the ordinate axis. To calculate the constant *K*_2_, it is necessary to measure the drug concentration either in the extracellular medium ([*L*_*e*_]) or in the cytosol ([*L*_*i*_]) (see Fig. 1*a*). Similarly, determining the constant *K*_3_, requires measuring the nanoparticle concentration either in the extracellular medium ([*Q*_*e*_]) or in the cytosol ([*Q*_*i*_]) (see Fig. 1*b*).

**Fig. 1.**
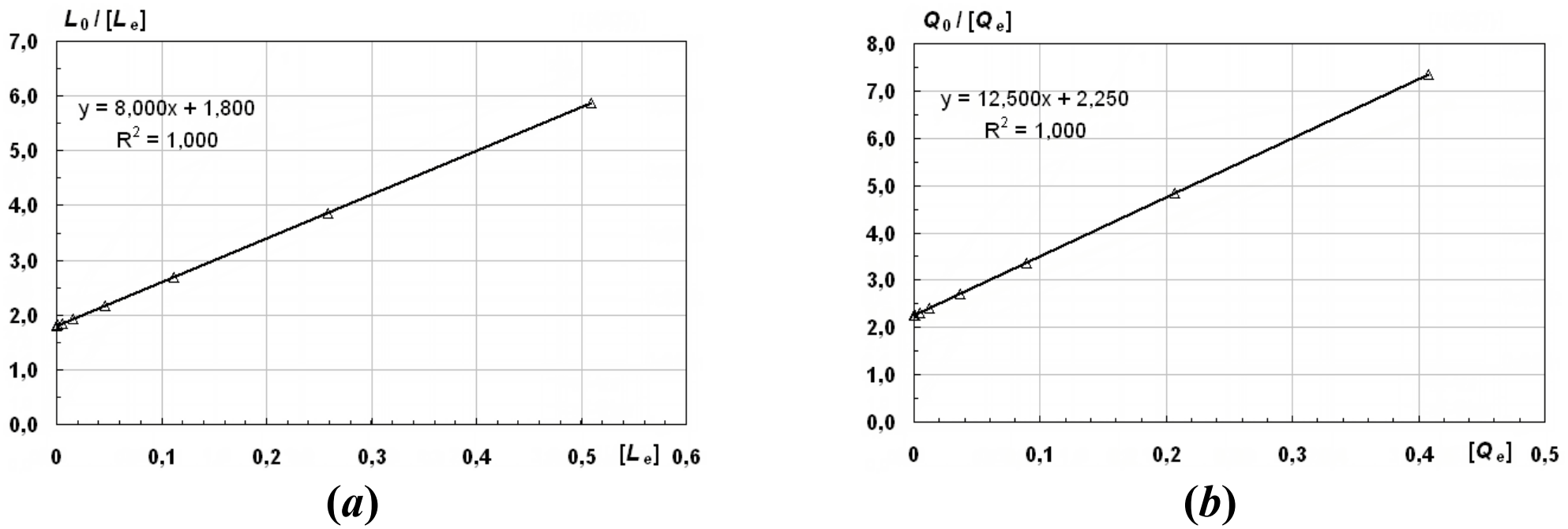
Calculation of the kinetic constants based on the linearisation method for mechanism (3), with kinetic constants *K*_1_ = 4, *K*_2_ = 0.8, *K*_3_ = 1.25, and *α* = 1.5, where *a* is the linear relationship between 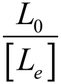 and the drug concentration in the extracellular space, [*L*_*e*_], at identical total drug and nanoparticle concentrations, *L*_0_ = *Q*_0_ (see Equation (22)); the straight line intersects the *Y*-axis at a point *K*_2_ + 1; *b* is the linear relationship between 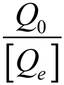 and the nanoparticle concentration in the extracellular space [*Q*_*e*_] at the same total drug and nanoparticle concentrations, *L*_0_ = *Q*_0_ (see Equation (23)); the straight line intersects the *Y*-axis at a point *K*_3_ + 1.

Equations (26) and (27) do not become linear when the total drug and nanoparticle concentrations are equal. However, if the complex concentration in the extracellular medium ([*LQ*_*e*_]) or cytosol ([*LQ*_*i*_]) can be measured, the constants *K*_1_, *αK*_1_ and *αK*_2_*K*_3_ can also be calculated using the following equations:

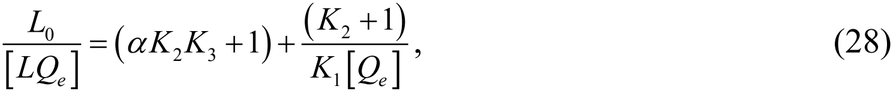

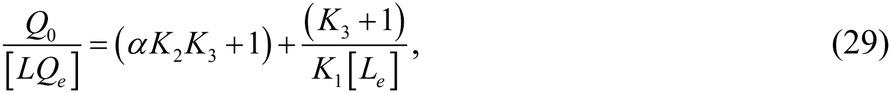

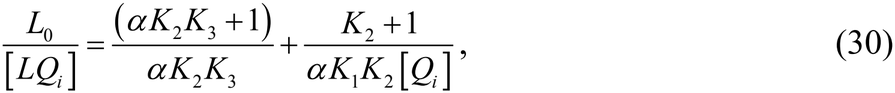

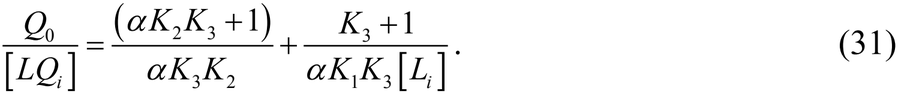

If measuring the complex concentrations is difficult, the kinetic constants may be calculated using only the drug and nanoparticle concentrations:

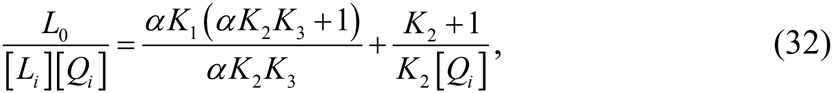

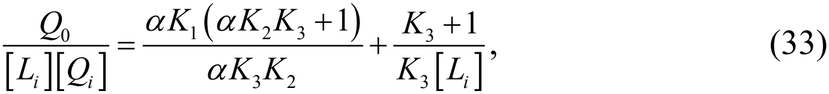

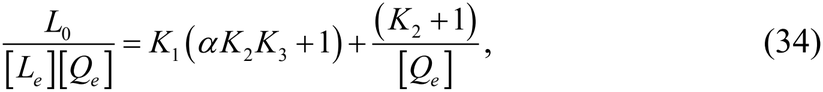

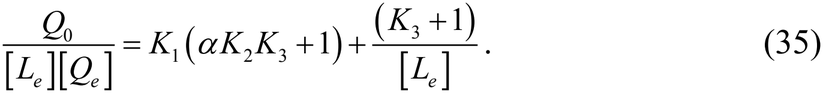

However, without knowing the concentrations of the complexes, *K*_1_ and *αK*_2_*K*_3_ cannot be calculated separately; only their product, or more precisely, (*αK*_2_*K*_3_ + 1) *K*_1_, can be determined.

Thus, when the drug, nanoparticle, and complex concentrations in the extracellular space have been measured, all equilibrium constants can be calculated using Equations (22), (23) and (28) or (29). These values can then be used to determine the drug, nanoparticle and complex concentrations in the cytosol. Conversely, if the drug, nanoparticle and complex concentrations in the cytosol are measured, Equations (24), (25) and (30) or (31) can be used to calculate all the equilibrium constants, which can then be used to determine the drug, nanoparticle and complex concentrations in the extracellular space.

Equations (18)–(20) can also be written without square roots:

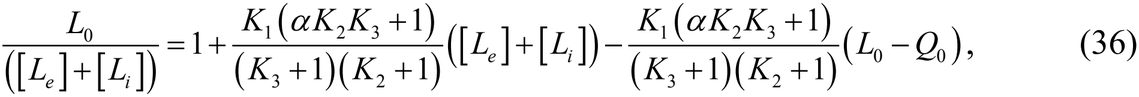

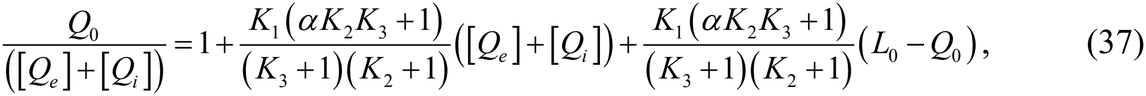

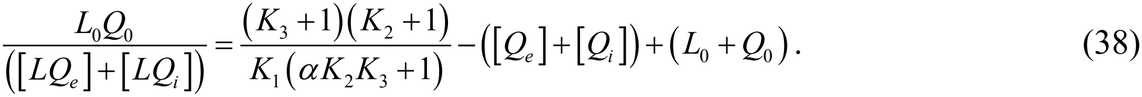

The ratio of the total equilibrium concentrations of the complexes, drugs and nanoparticles equals the ratio of the equilibrium constants:

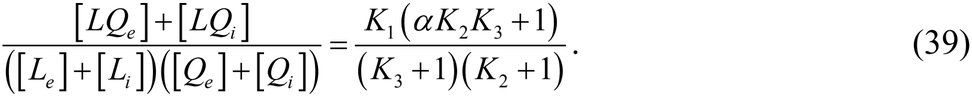

As noted previously, drug molecules and nanoparticles may carry opposite charges and form a complex through electrostatic attraction. This raises the question of whether the distribution of drugs and nanoparticles will follow the Donnan distribution [43]. As we previously demonstrated [44], regardless of whether ions or molecules penetrate the membrane, the ion distribution follows the Donnan distribution. However, unlike the systems studied by Donnan [43], in which ions are formed through the dissociation of molecules in stoichiometric amounts, the initial drug and nanoparticle concentrations in model (3) do not correspond to the stoichiometry of the complex. For this model, equation

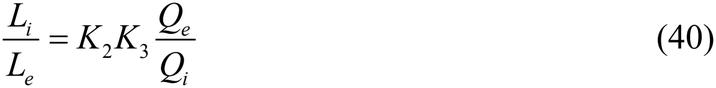

can be written, according to which the drug and nanoparticle concentrations follow the Donnan distribution when the product of the constants *K*_2_ and *K*_3_ equals one. It can be expected that the equilibrium constants *K*_2_, *K*_3_ and *αK*_2_*K*_3_ will be close to one because the cell membrane separates two aqueous solutions. However, they may be influenced by various factors that are difficult to account for.

One of these factors may be the EPR effect. Another may be the formation of a protein “corona” [20, 27] on nanoparticles and complexes, resulting from interactions between the nanoparticles and various substances dissolved in the extracellular space. The corona’s composition may change slightly in the cytosol. Consequently, nanoparticles entering and leaving the cytosol may have different rate constants. The complex’s dissociation constant may also be affected by substances in the surrounding medium that compete for binding to the nanoparticle. It can be assumed that, owing to the high surface energy of the nanoparticles, they will predominantly be located near the membranes, where the local physicochemical parameters may differ from those in the bulk. Notably, under experimental conditions, the system will be in a steady state, whose characteristics will differ slightly from those of an equilibrium state. All these factors may influence the rate and equilibrium constants; therefore, the equilibrium constants determined experimentally may be regarded as apparent.

### Dependence of the intracellular drug concentration on the administered dose *L*_*0*_

Model (3) involves only two parameters—*L*_0_ and *Q*_0_—and varying them makes it possible to influence the drug concentration in the cytosol of the affected cell. In this regard, let us analyse how the drug concentration inside the cell will change in response to an increase in *L*_0_ (with *Q*_0_ remaining constant) and an increase in *Q*_0_ (with *L*_0_ remaining constant).

First, consider the case in which the total concentration of the administered drug *L*_0_ is increased without changing the total nanoparticle concentration *Q*_0_. Calculations suggest that, under the condition *L*_0_ >> *Q*_0_, the concentration [*L*_*i*_], like [*L*_*e*_], increases almost linearly with the concentration *L*_0_ (Fig. 2*a*, curve 1):

**Fig. 2.**
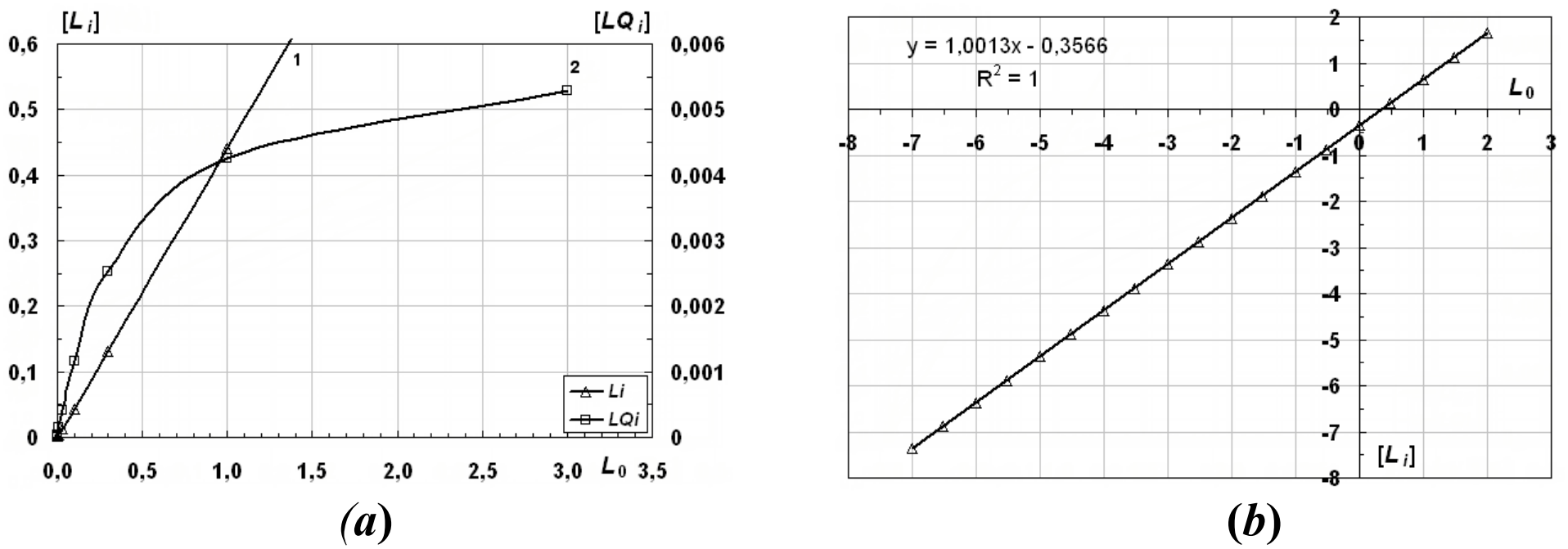
Dependence of the drug concentration in the cell cytosol on the total dose of administered drug *L*_0_ at a fixed nanoparticle concentration *Q*_0_ = 0.01 M for mechanism (3), with kinetic constants *K*_1_ = 4, *K*_2_ = 0.8, *K*_3_ = 1.25, *α* = 1.5, where *a* is the dependence of [*L*_*i*_] (curve 1) and [*LQ*_*i*_] (curve 2) on *L*_0_ and *b* is the dependence of [*L*_*i*_] on *L*_0_ (in double logarithmic coordinates); the curve intersects the *Y*-axis at a point approximately equal to 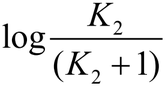 (note that 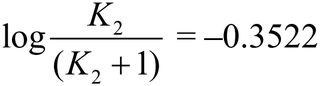).

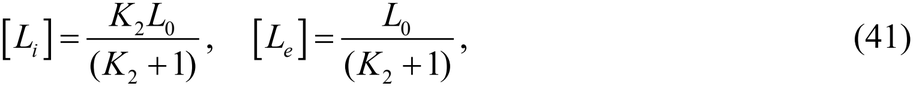

or using logarithmic scales (Fig. 2*b*), as follows:

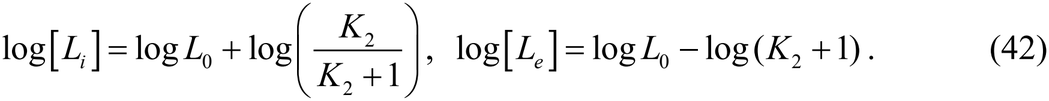

In this case, the slopes of the lines are approximately equal to one, and they intersect the *Y*-axis at points with coordinates of approximately log 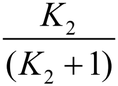 (see Fig. 2*b*) and 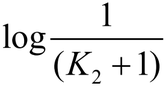, respectively. To understand why this occurs, we can rewrite Equation (24) in the following form:

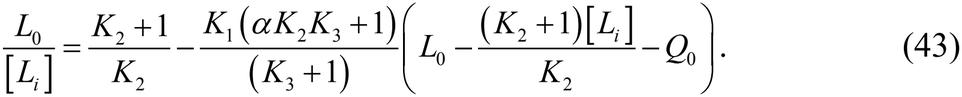

The factor in parentheses can be written as (*L*_0_ −[*L*_*e*_] −[*L*_*i*_] − *Q*_0_) or −([*Q*_*e*_] + [*Q*_*i*_]). For a smaller *Q*_0_, this factor is closer to zero, and the influence of the second term in Equation (43) is weaker. In the absence of nanoparticles, this factor equals zero.

The concentration [*LQ*_*i*_] increases hyperbolically as the concentrations of *L*_0_ increases (see Fig. 2*a*, curve 2). At low *L*_0_ concentrations, where the relationship is linear, the slope depends on the concentration of *Q*_0_ and is equal to 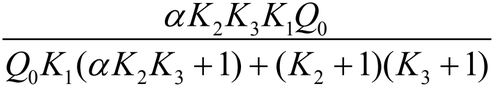. A similar dependence on *L*_0_ is observed for [*LQ*_*e*_]. For the latter dependence, the slope of the linear segment at low concentrations of *L*_0_ is 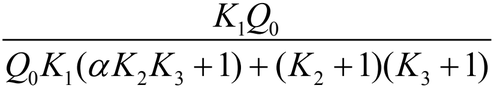.

The sum of the concentrations [*L*_*i*_] and [*LQ*_*i*_] increases almost linearly with the concentration of *L*_0_ (provided that *L*_0_ > *Q*_0_), because under these conditions, [*L*_*i*_] is greater than [*LQ*_*i*_] (see Fig. 2*b*).

The concentrations [*Q*_*i*_] and [*Q*_*e*_] decrease with increasing concentration of *L*_0_. At low concentrations of *L*_0_ (when *L*_0_ << *Q*_0_), the concentrations [*Q*_*i*_] and [*Q*_*e*_] change only slightly, and their plateau values are determined by the equations as follows:

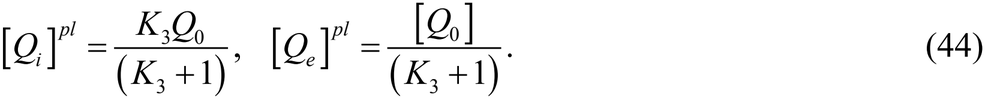

Thus, increasing in the total concentration of the administered drug, *L*_0_ (provided that *L*_0_ >> *Q*_0_), increases its concentration in both the cytosol and the extracellular space. Under these conditions, drug distribution between the cytosol and extracellular space is determined primarily by the equilibrium constant *K*_2_. For example, the drug is distributed nearly equally between the cytosol and extracellular space when *K*_2_ = 1, whereas its concentration in the cytosol is twice as high when *K*_2_ = 2.

### Dependence of the intracellular drug concentration on the administered dose *Q*_*0*_

As the concentration of *Q*_0_ increases while the concentration of *L*_0_ remains constant, the concentration of *L*_*i*_ decreases monotonically, whereas the relationship between the concentrations [*LQ*_*i*_] and *Q*_0_ is hyperbolic (Fig. 3*a*). Consequently, the graph of the sum of the concentrations ([*L*_*i*_] + [*LQ*_*i*_]) as a function of *Q*_0_ exhibits two plateaus (Fig. 3*b*): at low concentrations of *Q*_0_ (when *L*_0_ >> *Q*_0_), the concentration [*L*_*i*_] is significantly greater than the concentration [*LQ*_*i*_], but it changes little under these conditions, forming the first plateau. At high concentrations of *Q*_0_ (when *Q*_0_ >> *L*_0_), conversely, the concentration [*LQ*_*i*_] is significantly greater than [*L*_*i*_]. However, it also changes little under these conditions because of the hyperbolic relationship between [*LQ*_*i*_] and *Q*_0_, forming the second plateau. The plateau levels for [*LQ*_*i*_] and [*LQ*_*e*_] at high concentrations of *Q*_0_ are determined by the equations

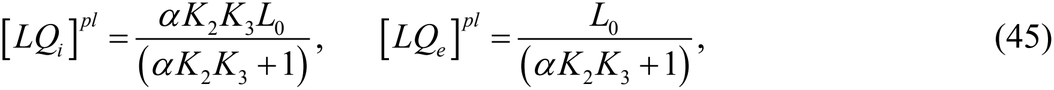

**Fig. 3.**
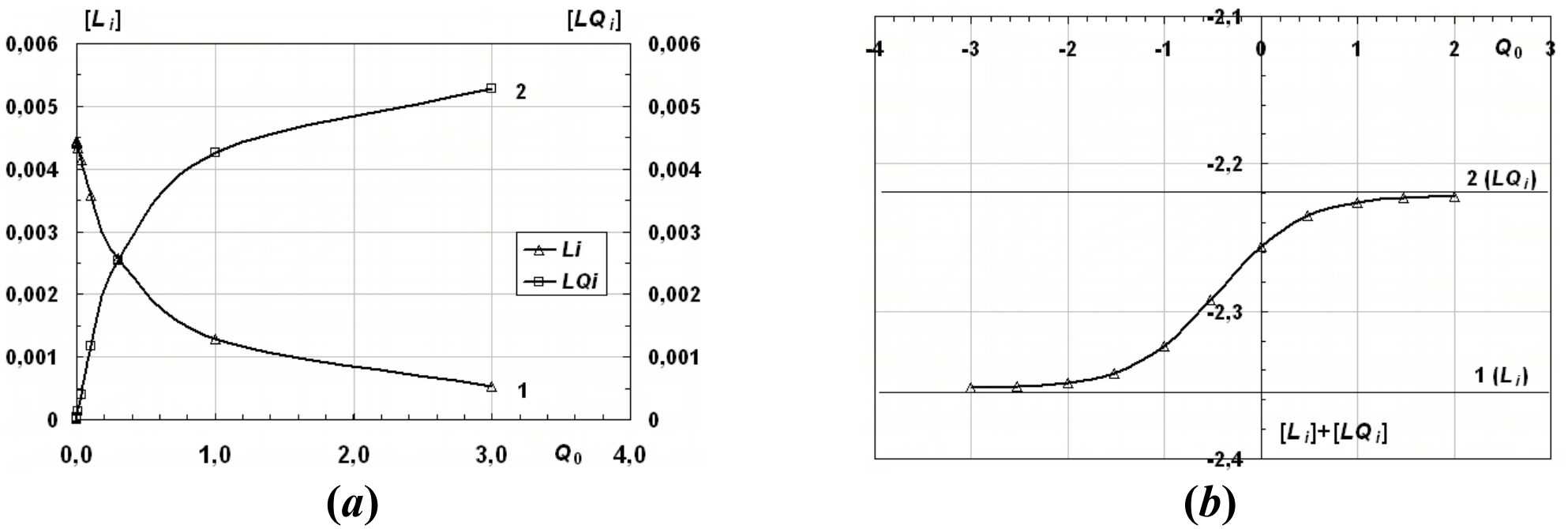
Dependence of the drug concentration in the cell cytosol on the total concentration of administered nanoparticles *Q*_0_, at a fixed total administered drug concentration of *L*_0_ = 0.01 M, for mechanism (3), with kinetic constants *K*_1_ = 4, *K*_2_ = 0.8, *K*_3_ = 1.25, and *α* = 1.5. Here, *a* is the dependence of [*L*_*i*_] (curve 1) and [*LQ*_*i*_] (curve 2) on *Q*_0_, and *b* represents the two plateaus with the dependence of the total concentration of the drug and its complexes with nanoparticles ([*L*_*i*_] + [*LQ*_*i*_]) in the cell cytosol on *Q*_0_ (in double-logarithmic coordinates). The drug concentration in the cell cytosol, [*L*_*i*_], asymptotically decreases toward a plateau level (1) as the total administered nanoparticle concentration, *Q*_0_, decreases, whereas the complex concentration, [*LQ*_*i*_], asymptotically increases toward a plateau level (2) as the total administered nanoparticle concentration, *Q*_0_, increases.

whilst the plateau levels for [*L*_*i*_] and [*L*_*e*_] can be calculated using the equations

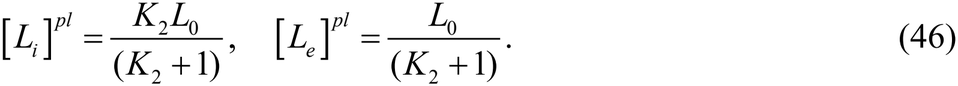

Calculations indicate that the concentrations [*Q*_*i*_] and [*Q*_*e*_], increase almost linearly with the concentration of *Q*_0_ (when *L*_0_ << *Q*_0_):

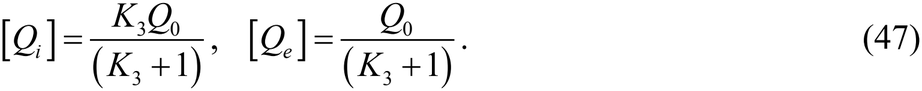

As with Equation (41), these equations can likewise be expressed on a logarithmic scale (see Fig. 4) as follows:

**Fig. 4.**
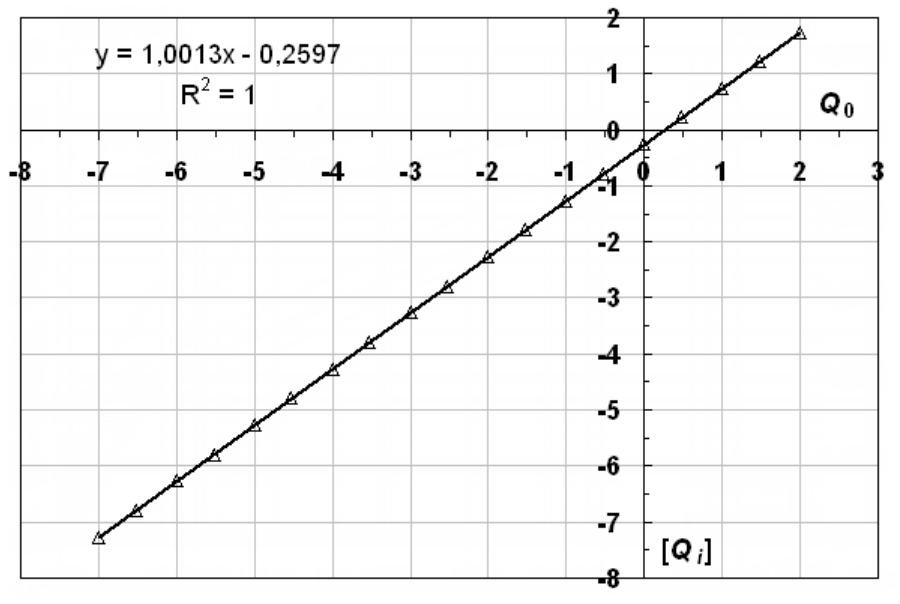
Dependence of the nanoparticle concentration in the cell cytosol [*Q*_*i*_] on the total administered nanoparticle concentration *Q*_0_ (in double-logarithmic coordinates) for mechanism (3), with kinetic constants *K*_1_ = 4, *K*_2_ = 0.8, *K*_3_ = 1.25, and *α* = 1.5 and a fixed total drug concentration of *L*_0_ = 0.01 M. The curve intersects the *Y*-axis at a point approximately equal to log 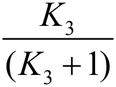 (note that 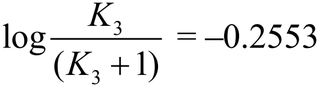).

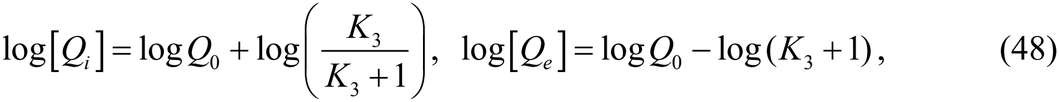

where the slopes of the lines are approximately one, and the *Y*-intercepts are approximately 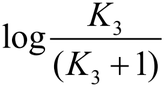 (see Fig. 4) and 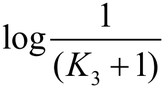, respectively.

Thus, an increase in the total concentration of the administered nanoparticles *Q*_0_ decreases the drug concentration in the cytosol, but increases the concentration of the complex. Consequently, the total drug concentration in the cytosol ([*L*_*i*_] + [*LQ*_*i*_]) varies within a relatively narrow range between two plateau levels (see Fig. 3*b*): at low concentrations of *Q*_0_, the plateau level is determined by the concentration [*L*_*i*_], whereas at high concentrations of *Q*_0_, it is determined by the concentration [*LQ*_*i*_]. This range depends primarily on the total concentration of the administered drug *L*_0_ (which is fixed in this case) and the equilibrium constants *K*_2_ and *αK*_2_*K*_3_.

## Conclusion

The aim of this study was to develop a model of passive nanoparticle-mediated drug delivery into a target cell. In this model, drugs spontaneously form complexes with nanoparticles in the extracellular space, and the resulting complexes, along with free nanoparticles and unbound drug molecules, penetrate the cytosol via passive diffusion. Equations describing the equilibrium state of this system were derived. Analysis of these equations demonstrates that, using a linearisation approach, the equilibrium constants for all process steps can be determined if the equilibrium concentrations of the drug, nanoparticles and complexes in one of the compartments (extracellular or intracellular) are known.

The proposed model (3) makes it possible to predict intracellular drug accumulation by varying the administered doses of the drug and nanoparticles. It can be used to calculate equilibrium constants and determine the intracellular concentrations of drugs, nanoparticles and complexes in the cytosol, provided that their concentrations in the extracellular space can be measured. Knowing the kinetic constants, the process under investigation can be modelled to identify optimal conditions, determine which step is rate-limiting, predict the system’s behaviour under various conditions and more generally, gain a deeper understanding of how the process proceeds.

The proposed model could serve as a basis for more complex kinetic models. For example, it could be adapted to cases in which a single nanoparticle binds multiple drug molecules. Equations (5)–(9) can be expressed in terms of rate constants rather than equilibrium constants to describe time-dependent concentration profiles. Incorporating intracellular drug consumption or clearance would further adapt the model for *in vivo* applications, whereas the present equilibrium model (3) is primarily suited to *in vitro* studies.

